# Aurora kinase C prevents aneuploidy by regulating abscission timing during meiosis I in mouse oocytes

**DOI:** 10.64898/2026.12.01.770561

**Authors:** Shuang Tang, Marcus A. Begley, Karen Schindler

## Abstract

Control of abscission is essential for maintaining chromosome integrity because it provides the final opportunity to resolve chromosome segregation errors before cell division. In oocytes, a cell type with elevated chromosome segregation errors, the temporal control of oocyte abscission is poorly defined. Using live-cell imaging, we find that chromosome bridges and lagging chromosomes become trapped within the meiotic midbody (mMB) and are associated with pronounced abscission delay during meiosis I in mouse oocytes. In some oocytes, these segregation errors resolve during the delay, indicating that chromosome segregation remains actively monitored during telophase I. We identify that Aurora kinase C (AURKC), the germ cell-enriched *Aurk*, is critical to control abscission timing. Consistent with this role, chromosome bridges triggered prolonged maintenance of an open intracellular canal that delayed abscission, whereas AURKC inhibition abolished this protective response. The oocyte mMB adopts a unique ring and cap-like structure which consists of centralspindlin proteins KIF23/MKLP1 and RACGAP1. In oocytes with chromosome bridges, the mMB cap substructure is lost, leaving behind a mMB ring. Moreover, whereas AURKC association KIF23 was limited to the ring/cap junction in normal conditions, induction of chromosome bridges caused AURKC and KIF23 co-localization in the remaining ring. Expression of a non-phosphorylatable KIF23-S904A mutant in oocytes phenocopied AURKC inhibition, suggesting that AURKC-KIF23 phosphorylation underlies temporal regulation of abscission. Together, these findings identify an oocyte-specific abscission temporal-control mechanism that couples cytokinesis progression to chromosome segregation fidelity and establish AURKC as a critical protector of meiotic genome integrity.

**Significance Statement:** Faithful chromosome inheritance is not fully secured until cytokinesis is complete at abscission. However, whether oocytes actively coordinate abscission with chromosome segregation fidelity is unknown. We show that chromosome segregation errors trigger a protective delay in abscission during mouse meiosis I and identify Aurora kinase C (AURKC) as a key regulator. Through AURKC-dependent KIF23/MKLP1 phosphorylation at the meiotic midbody, oocytes maintain a temporal window that allows chromosome segregation errors to be resolved before irreversible cell separation. This mechanism involves dynamic remodeling of the meiotic midbody in response to chromosome bridges, linking chromosome segregation status to abscission timing. Disruption of this pathway accelerates cytokinesis and increases aneuploidy. Our findings reveal that abscission timing is critical for genome protection in mammalian eggs.

## Introduction

Aneuploidy, the incorrect number of chromosomes in a cell, is a leading cause of early miscarriage in humans and therefore a significant source of infertility (1, 2). Notably, many aneuploidies originate from errors in meiosis I (MI) in oocytes (2, 3). Because accurate chromosome segregation relies on the meiotic spindle and chromosome alignment, significant efforts have focused on mechanisms of spindle assembly and chromosome-centric defects which occur prior to anaphase I onset (referred to here as ‘early MI’) (reviewed in (4, 5)). However, chromosome segregation is not complete until cytokinesis concludes during ‘late MI’, when unresolved or newly emerging segregation errors, such as lagging chromosomes and chromosome bridges, can still compromise chromosome inheritance (6–8). How cytokinesis is regulated to ensure proper chromosome segregation in oocytes remains largely unexplored.

Cytokinesis, which begins during late anaphase when chromosomes are separated and ends at abscission when membranes between the two new cells are severed, requires exquisite spatiotemporal coordination between the spindle microtubules and cytoplasmic partitioning. As cytokinesis proceeds, the anaphase central spindle transitions into an electron dense region called a midbody (MB), which helps coordinate abscission (9, 10). In oocytes, the meiotic midbody (mMB) forms in early telophase I and is positioned between the emerging metaphase II egg and first polar body (PB), a smaller, non-functional daughter cell. The mMB has a unique cap-like structure that protrudes toward the PB and is composed of Centralspindlin complex proteins KIF23/MLKP1 and RACGAP1 (11). In all cells, the timing of abscission is critical because premature progression risks loss of lagging chromosomes or damage of chromosome bridges which results in aneuploidy, whereas excessive delay leads to cytokinesis failure and polyploidy (12–15). Therefore, controlling abscission timing is a checkpoint-like step that can postpone the physical cellular separation until chromosome segregation is properly complete (9, 16–18).

Abscission onset therefore marks the time in which oocytes can no longer correct segregation errors. Thus, elucidating the mechanisms that govern cytokinesis progression and abscission is essential for understanding the origins of egg aneuploidy.

The Aurora protein kinases (AURKs) are serine/threonine kinases that orchestrate many cellular processes including spindle assembly, chromosome segregation, and cytokinesis in mitosis and meiosis (6, 19). In mitosis, AURKA primarily regulates centrosome maturation and spindle assembly, whereas AURKB, the catalytic subunit of the chromosomal passenger complex (CPC), controls kinetochore–microtubule attachments and coordinates cytokinesis when it relocalizes from centromeres to the central spindle and midbody (19, 20). Upon anaphase onset, AURKB phosphorylates kinesin KIF23/MKLP1 at conserved C-terminal serine residues to promote central spindle organization and cytokinesis progression (21, 22). Sustained AURKB activity at the midbody maintains KIF23/MKLP1 phosphorylation and delays abscission in response to chromosome bridges, thereby coupling abscission timing to chromosome segregation fidelity (16).

AURKC, the germ cell-enriched AURKB paralog, has overlapping yet specialized functions in oocytes (23–25). Specifically, AURKC is uniquely required to correct erroneous kinetochore-microtubule attachments in MI (23, 26). Although AURKC is implicated in regulating MI cytokinesis (27, 28), the molecular and spatiotemporal mechanisms by which AURKC orchestrates cytokinesis and maintains cytokinesis fidelity require further investigation. In mitosis, midbody-localized AURKB delays abscission to allow for chromosome bridge correction (16). In meiosis, anaphase I bridges occur when AURKC is retained on chromosomes (29). It is unknown, however, if control of abscission onset through Aurora kinase signaling is conserved during MI. Because AURKC is the predominant CPC kinase (20), and because mutation of KIF20A, a kinesin motor protein that transports AURKC to the mMB, leads to increased meiotic aneuploidy (27), we hypothesized that AURKC is critical to the temporal regulation of abscission in oocytes during MI. By acutely inhibiting AURKC at anaphase I onset and performing high-resolution microscopy and live oocyte imaging, we demonstrate that AURKC prevents meiotic aneuploidy by phosphorylating KIF23/MKLP1 at the mMB, thereby coordinating timely cytokinesis progression by temporal regulation of abscission.

## Results

### Chromosome bridges and lagging chromosomes cause delayed abscission during oocyte meiosis I

In mitotic cytokinesis, lagging chromosomes and chromosome bridges are among the most frequent segregation errors and constitute a major source of aneuploidy (14, 15). These errors are commonly observed in human oocytes examined during anaphase I, with reported incidences reaching as high as 76% (7, 8). Furthermore, chromosome bridges and lagging chromosomes that remain in the center of the meiotic spindle, which are observed in approximately 39% of human oocytes, are also likely to increase aneuploidy risk (7). However, the incidence of lagging chromosomes and chromosome bridges during MI cytokinesis and their association with abscission timing has not been comprehensively assessed.

To address this gap in knowledge, we performed high resolution live-cell imaging of mouse oocytes undergoing MI cytokinesis. We observed lagging chromosomes and chromosome bridges in 10.3 ± 6.4% and 7.5 ± 5.7% of oocytes, respectively, yielding an overall segregation-error frequency of 17.8 ± 6.6% (mean ± SD; n = 137; Fig. 1A, B). These segregation errors were classified into three categories: off-centered lagging chromosomes, in which a few chromosomes lagged but did not remain in the spindle center (7.5 ± 4.2%); centered lagging chromosomes, in which chromosomes persisted at the spindle center during telophase I (2.8 ± 4.2%); and chromosome bridges (Fig. 1A, B). Notably, centered lagging chromosomes and chromosome bridges became trapped at the mMB, which was marked by KIF23-mCherry (Fig. 1C). Together, these mMB-trapped chromosomes were detected in 10.3 ± 7.5% of all oocytes analyzed (Fig. 1B). These data demonstrate that chromosome segregation-lag or bridge defects occur at a measurable, albeit low, frequency during mouse MI cytokinesis. Furthermore, examination of fixed anaphase I and telophase I oocytes revealed similar defects in otherwise unperturbed MI (Fig. S1), confirming that these phenotypes are intrinsic to oocyte meiosis and not induced by live imaging stress.

**Figure 1.**
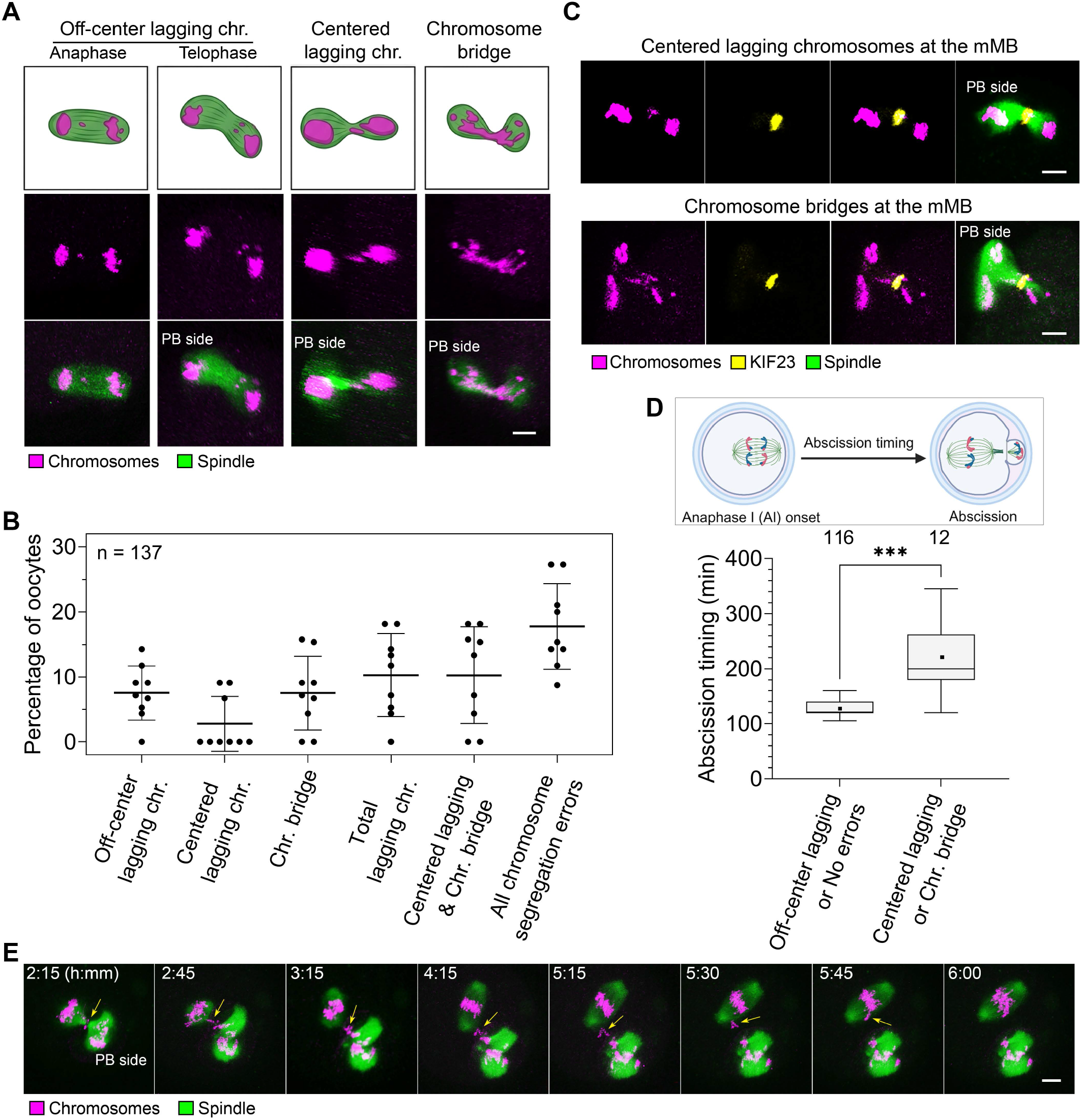
Chromosome bridges and lagging chromosomes at the meiotic midbody cause delayed abscission to allow error correction. **(A)** Representative still images from live-cell imaging showing chromosome segregation errors during meiosis I cytokinesis. Chromosomes (magenta) and microtubules (green) were visualized using SPY555-DNA and SPY650-tubulin, respectively. Schematic illustrations of each phenotype are shown above the corresponding images. Chr., chromosome; PB, polar body. **(B)** Quantification of the frequencies of chromosome segregation errors shown in (A). Data are presented as mean ± SD. Each circle represents one independent experiment (n = 9 independent experiments; 137 oocytes in total). **(C)** Representative still images showing centered lagging chromosomes (top) and chromosome bridges (bottom) trapped in the meiotic midbody (mMB). Images are from live oocytes expressing KIF23-mCherry (mMB; yellow) and stained with SPY555-DNA (chromosomes; magenta) and SPY650-tubulin (spindle; green). **(D)** Quantification of abscission timing, defined as the interval between anaphase I onset and abscission completion (top schematic, created using BioRender). The box plot shows the median (horizontal lines), mean (black squares), 25th and 75th percentiles (boxes), and 5th and 95th percentiles (whiskers). Numbers above each box indicate the number of oocytes analyzed. Values below the plots indicate mean ± SEM. Statistical significance was determined using an unpaired two-tailed Welch’s *t*-test (*P* = 0.0004). Nine oocytes exhibiting furrow regression were excluded from the abscission timing analysis because they failed to complete cytokinesis. **(E)** Live-cell imaging micrographs from Movie S1 showing the correction of a chromosome-segregation error during abscission delay. Time is shown in h:min, with anaphase I onset set to 0:00. Arrows indicate the mis-segregated chromosome that reunites with the MII spindle. All scale bars represent 10 µm.

In mitotic cells, abscission timing is measured from complete furrow ingression to daughter-cell separation (12, 16). However, complete furrow ingression is difficult to unambiguously define in oocytes because of their complex furrow geometry. We instead used anaphase I onset, identified by the initial separation of homologous chromosomes, as a reference point. Throughout our experiments, we defined abscission timing as the interval from anaphase I onset to the final severing of the spindle and physical separation of the oocyte and PB. Using this framework, oocytes that harbored centered lagging chromosomes or chromosome bridges exhibited a pronounced delay, completing abscission 220.4 ± 19.1 min after anaphase I onset versus 126.2 ± 1.3 min in normal oocytes and those with off-centered lagging chromosomes (mean ± SEM; *P* = 0.0004; Fig. 1D). Intriguingly, we observed that these mis-segregated chromosomes resolved during the abscission delay in some oocytes (Fig. 1E and Movie S1), suggesting that a mechanism for the temporal regulation of abscission exists that can allow time to correct segregation errors. Given that these mis-segregated chromosomes were mMB-localized (Fig. 1B), the findings further implicate the mMB in coordinating delay.

### AURKC localizes to the meiotic midbody during oocyte cytokinesis

In mitotic cells, AURKB is an established regulator of cytokinesis and abscission timing when chromosome bridges are present (16, 21, 22). However, no endogenous active AURKB protein was detected in telophase I oocytes (Fig. 2C) (28), indicating that these functions should rely on alternative Aurora kinase activities. AURKC localizes to mMBs in telophase I oocytes (27, 28), but detailed spatiotemporal dynamics throughout MI cytokinesis requires further characterization.

**Figure 2.**
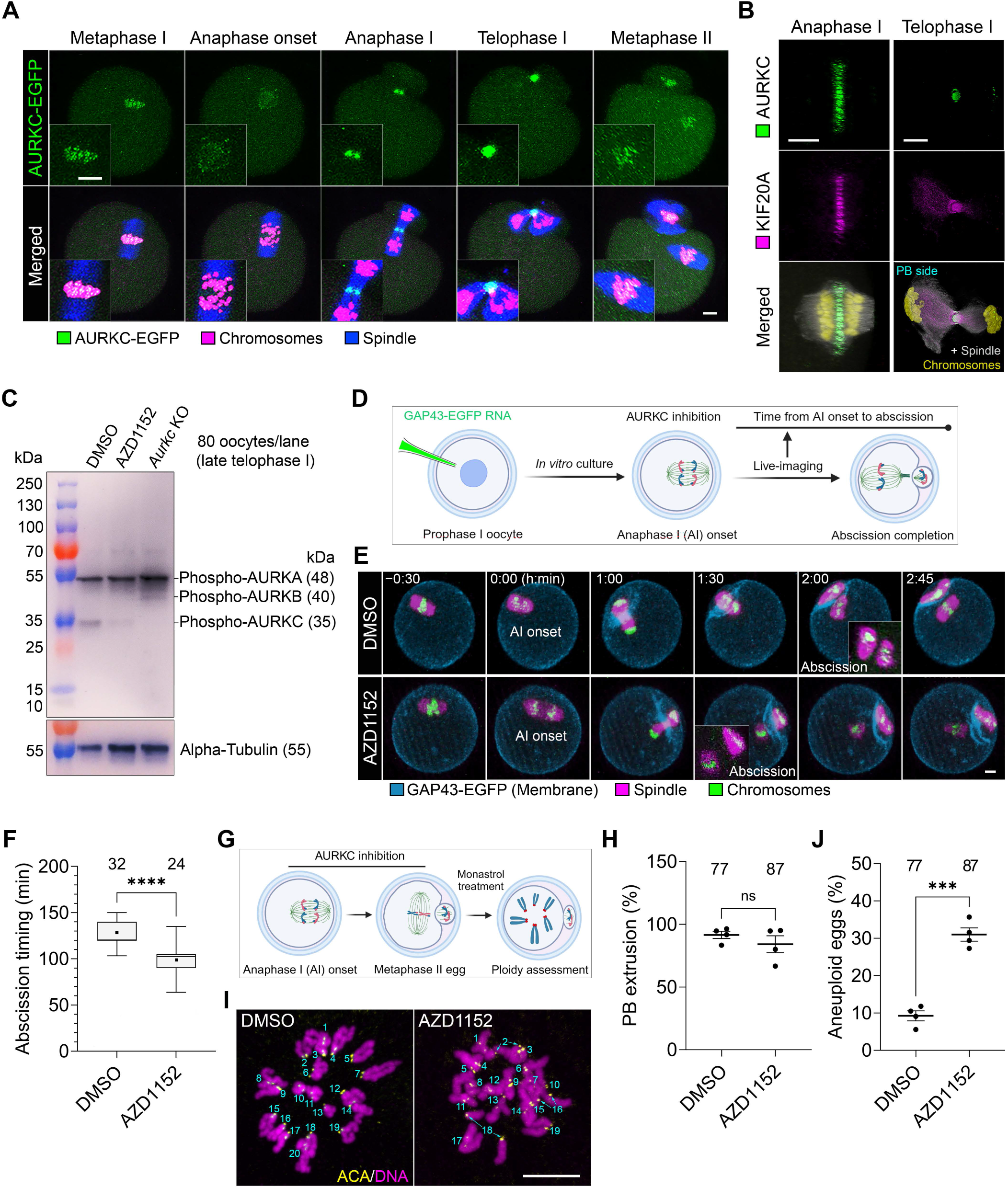
AURKC prevents egg aneuploidy by regulating abscission onset timing during meiosis I. **(A)** Live-cell imaging micrographs showing the localization of AURKC-EGFP (green) during meiotic progression (n = 27 oocytes, 3 replicates). Chromosomes and microtubules were visualized with SPY555-DNA (magenta) and SPY650-tubulin (blue), respectively. Insets show magnified views of the chromosomal region or midbody. **(B)** Representative confocal images showing endogenous AURKC (green) enrichment at the spindle midzone (anaphase I: n = 26, 3 replicates) and midbody (telophase I: n = 33, 3 replicates), marked by KIF20A (magenta). Chromosomes and spindle microtubules are labeled with DAPI (yellow) and anti-tubulin antibodies (gray), respectively, in merged images. PB, polar body. **(C)** Western blot detecting the activating phosphorylation of AURKA, B, and C in AZD1152-treated oocytes. *Aurkc* knockout (KO) oocytes demonstrate specificity of the pan-phospho-AURK antibody. Alpha-tubulin was used as loading control. **(D)** Schematic of the experimental workflow for measuring abscission timing, created with BioRender. **(E)** Representative stills from live-cell imaging of DMSO- and AZD1152-treated oocytes expressing GAP43-EGFP (membrane; cyan) and stained with SPY555-DNA (chromosomes; green) and SPY650-tubulin (spindle; magenta). Insets highlight spindle separation at abscission. Time is shown in h:min, with anaphase I onset set to 0:00. **(F)** Quantitative analysis of abscission timing from (E). The box plot shows the median (horizontal lines), mean (black squares), 25th and 75th percentiles (boxes), and 5th and 95th percentiles (whiskers). Numbers above each box indicate the number of oocytes analyzed (DMSO, *n* = 32; AZD1152, *n* = 24) from four replicates. Values below the boxes indicate mean ± SEM. Statistical significance was determined using a two-tailed unpaired *t*-test (**** *P* < 0.0001). **(G)** Schematic of the experimental strategy for ploidy assessment created using BioRender. **(H)** Polar body extrusion rates in DMSO- and AZD1152-treated oocytes. **(I)** Representative confocal projections of *in situ* chromosome spreads to assess aneuploidy in metaphase-II eggs after monastrol treatment. Chromosomes were labeled with DAPI (magenta) and kinetochores with anti-centromere antibodies (ACA; yellow). Sister kinetochore pairs are numbered, and arrows indicate separated sister chromatids. **(J)** Percentage of aneuploid metaphase-II eggs from DMSO and AZD1152 groups. Four independent experiments were performed (DMSO, n = 77; AZD1152, n = 87). Data are presented as mean ± SEM and analyzed using a two-tailed unpaired *t*-test. ns, non-significant difference; *** *P* < 0.001. All scale bars represent 10 µm.

Because kinase localization is tightly coupled to function, we sought to delineate the dynamic localization pattern of AURKC. To this end, we expressed AURKC-EGFP in oocytes and performed live-cell imaging; with chromosomes and spindle microtubules labeled with SPY555-DNA and SPY650-tubulin, respectively, enabling tracking of Aurora localization relative to these structures during cytokinesis. AURKC-EGFP localized to centromeres and the inter-chromatid axis of bivalents at metaphase I, relocalized to the spindle midzone at anaphase I, accumulated at the mMB at telophase I, and subsequently returned to centromeres of sister chromatids at metaphase II (Fig. 2A). In parallel, we conducted immunofluorescence on fixed oocytes to validate the live-imaging observations. Similar to exogenous AURKC-EGFP, endogenous AURKC colocalized with KIF20A at the anaphase I midzone and telophase I mMB (Fig. 2B).

Together, these results indicate that AURKC is localized in a region where it could participate in temporal regulation of abscission during MI cytokinesis.

### AURKC activity is essential for controlling abscission timing during meiosis I

To investigate the role of AURKC in the temporal regulation of abscission, we inhibited AURKC starting at anaphase I onset using 0.1 µM AZD1152 and observed meiotic progression. This concentration of inhibitor selectively blocks AURKC activity without affecting AURKA activity (30), which we re-confirmed in telophase I-staged oocyte lysates (Fig. 2C). Furthermore, the western blot showed that only when AURKC was absent (*Aurkc* KO) did active AURKB become detectable, indicating its compensatory upregulation in *Aurkc* KO oocytes (Fig. 2C). Therefore, we focused our analysis on AURKC and excluded AURKB from our interpretations of the data.

While culturing oocytes in AZD1152, we observed that AURKC-inhibited oocytes initiated PB extrusion earlier than DMSO-treated control oocytes (Fig. S2A; Movie S2). To further verify this phenotype, we performed time-lapse imaging to monitor PB extrusion initiation (PBE-I), identified by the first visible outward protrusion of the nascent PB. Consistently, AURKC inhibition significantly accelerated PBE-I compared with control oocytes (Fig. S2B, C). Linear regression analysis further confirmed this acceleration, revealing a steeper slope of PBE-I progression over time in AZD1152-treated oocytes compared to DMSO controls (0.6027 vs 0.3018; *P* < 0.0001). Next, to precisely quantify abscission timing in real time, oocytes were microinjected with GAP43-EGFP to label the membrane and incubated with SPY-labeled dyes to visualize spindle microtubules and chromosomes. Following AURKC inhibition at anaphase I onset, cytokinesis progression was monitored by live-cell imaging (Fig. 2D). The interval from anaphase I onset to the point at which two new spindles resolved and GAP43-labeled membranes fully separated in the egg and PB was used as a measure of abscission timing (Fig. 2E; Movie S3). Quantification revealed that AURKC inhibition significantly shortened abscission timing compared with control oocytes by approximately 28 min (99.0 ± 3.3 min versus 127.2 ± 2.4 min; *P* < 0.0001; Fig. 2F). These findings demonstrate that AURKC activity is required to control abscission onset timing and thereby prevent premature abscission.

### Abscission timing is critical for ensuring egg euploidy

To investigate whether abscission timing is important for euploidy, we inhibited AURKC at anaphase I onset and allowed oocytes to reach metaphase II (Fig. 2G). Loss of AURKC activity did not significantly affect PB extrusion rates (Fig. 2H). However, AURKC inhibition caused a significant increase in aneuploidy in metaphase II-arrested eggs (9.2 ± 1.4% vs 31.0 ± 1.8%; mean ± SEM; *P* = 0.0001; Fig. 2I, J), consistent with previous findings that AURKC is uniquely required for faithful chromosome inheritance in oocytes (25, 26). These findings support the hypothesis that proper abscission timing maintained by AURKC is essential for ensuring euploidy during oocyte MI.

### AURKC is required to delay abscission onset in the presence of chromosome segregation errors

Considering these findings of accelerated cytokinesis upon AURKC inhibition, we next asked whether AURKC is required to delay abscission when chromosome segregation errors arise. In mitosis, AURKB detects and corrects chromosome bridges in midbodies before abscission (16). Notably, we previously found anaphase I bridges when AURKC is retained on chromosomes after metaphase I (29), raising the possibility that AURKC performs a similar function to sense the mis-segregated chromosomes and delay abscission to allow chromosome correction during meiosis. To test this hypothesis, oocytes were treated with the topoisomerase II inhibitor ICRF-193 shortly before anaphase I onset to induce chromosome bridges (31). Chromosome dynamics and cytokinetic outcomes were subsequently monitored by live-cell imaging in the presence or absence of acute AURKC inhibition (Fig. 3A). In DMSO-treated oocytes, chromosome bridges persisted within an open intracellular canal between the telophase I oocyte and PB, likely providing time for error resolution (Fig. 3B; Movie S4). To determine whether the persistent chromosome bridge was the trigger for this abscission delay, we performed laser ablation to sever the bridge. Following bridge severing, oocytes rapidly completed abscission (Movie S5), demonstrating that unresolved chromosome bridges delay abscission, similar to a checkpoint mechanism (9, 16, 18). In contrast, AURKC-inhibited oocytes failed to maintain a canal and instead the oocytes predominantly underwent furrow regression (Fig. 3B; Movie S4), indicating that AURKC activity is required for chromosome bridge-induced abscission delay. To quantitatively assess these outcomes, cytokinetic fates were classified into three categories: stable canal maintenance, furrow regression, and bridge resolution followed by abscission (Fig. 3C). In control oocytes, most chromosome bridge-containing oocytes remained in a stable canal state (69.4%), whereas only 12.2% underwent furrow regression. Strikingly, AURKC inhibition abolished stable canal maintenance and resulted in furrow regression in 94.1% of oocytes (*P* < 0.0001; Fig. 3C). These findings demonstrate that AURKC is required to coordinate chromosome segregation with abscission timing. Loss of AURKC activity prevents oocytes from sustaining a protective abscission delay in response to chromosome bridges, leading to failure of intracellular canal maintenance and subsequent furrow regression and polyploidy.

**Figure 3.**
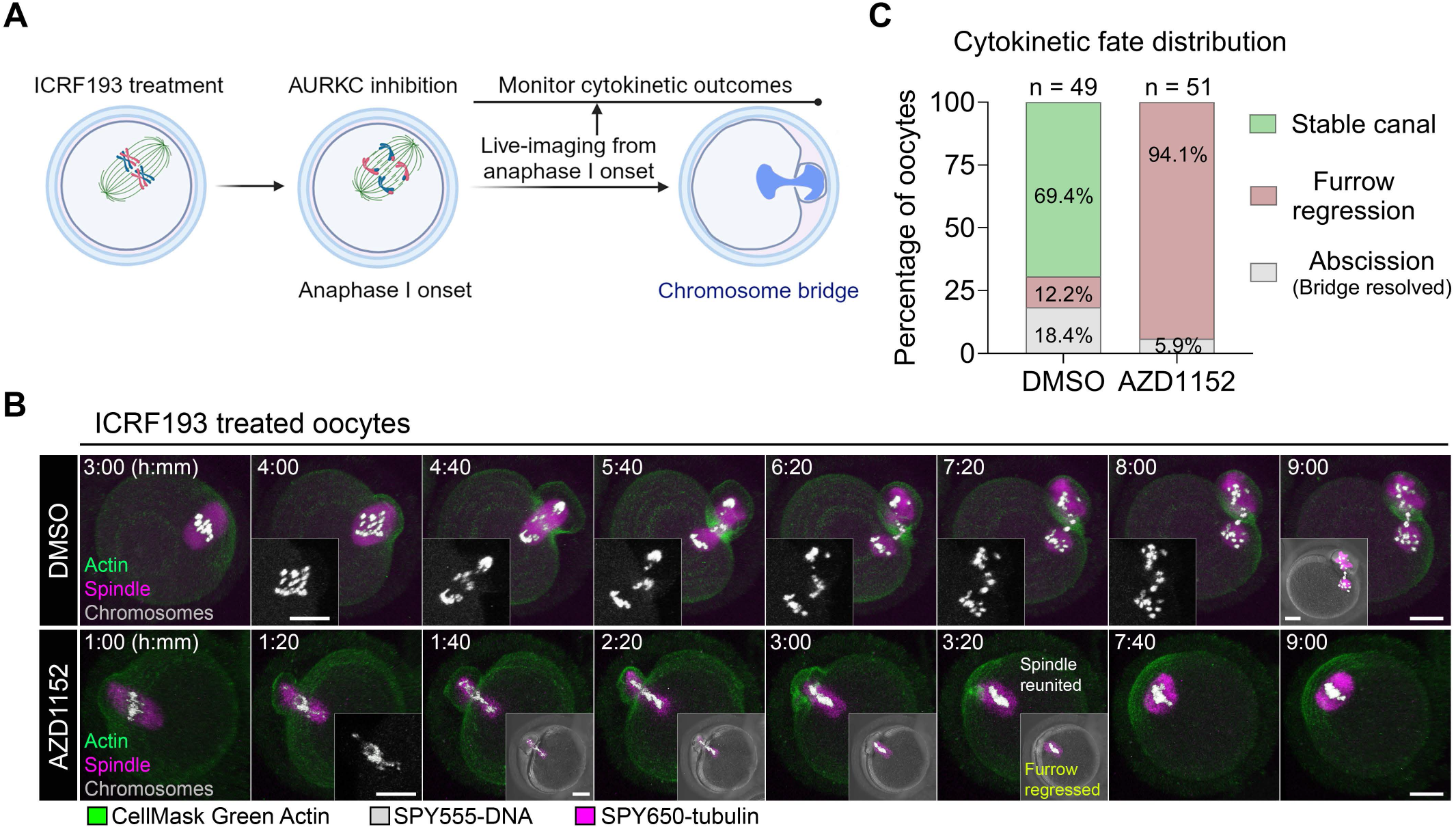
AURKC is required to delay abscission in response to chromosome bridges. **(A)** Schematic of experimental workflow. Made using BioRender. **(B)** Representative time-lapse images of ICRF-193-treated control and AURKC-inhibited oocytes stained with CellMask Green Actin (F-actin; green), SPY555-DNA (chromosomes; grey) and SPY650-tubulin (spindle; magenta). Insets highlight chromosome bridges or show the corresponding brightfield images, demonstrating sustained abscission delay in control oocytes and furrow regression in AURKC-inhibited oocytes. Time is shown as h:min, with the initiation of live imaging at approximately 9.5 h post-release designated as 0:00. Scale bar, 20 µm. **(C)** Distribution of cytokinetic outcomes in ICRF-193-treated oocytes in the presence or absence of AURKC inhibition. Percentages of oocytes exhibiting each outcome are indicated. Sample sizes (n) are shown above the bars. Data were collected from four independent experiments. Statistical significance was determined using Fisher’s exact test. *P* < 0.0001.

### AURKC-KIF23/MKLP1 engagement within the meiotic midbody is required for the temporal regulation of abscission

Having established that AURKC activity is required for oocytes to delay abscission in response to chromosome bridges, we next investigated how chromosome bridges influence midbody organization. Immunofluorescence analysis of ICRF-193-treated oocytes revealed striking changes of mMB morphology. KIF23/MKLP1, a marker of the mMB and its unique cap, lost its normal ring-and-cap structure leaving a ring-only structure that surrounded the persistent chromosome bridge. AURKC exhibited a similar localization pattern around the chromosome bridge (Fig. S3). This chromosome bridge-induced reorganization of the mMB is consistent with our laser ablation experiments, in which removal of the chromosome bridge rapidly permits abscission, supporting the idea that chromosome bridges are the initiating signal for abscission delay (Movie S5).

To delineate the precise spatial relationship between AURKC and KIF23/MKLP1 at the mMB, we expressed AURKC-mCherry in oocytes and performed high-resolution confocal microscopy. In control oocytes, the mMB maintained its characteristic cap and ring structure marked by KIF23/MKLP1. AURKC occupied two distinct subdomains, a pool at the core interior of the mMB cap, and an additional population at the cap-ring junction. Notably, only this junctional pool substantially overlapped with KIF23/MKLP1, whereas the core pool did not (Fig. 4A-C; Movie S6). This spatially restricted pattern of colocalization strongly suggests that the functional interaction between AURKC and KIF23/MKLP1 is confined to a specific sub-mMB domain to surveil chromosome segregation status. In striking contrast, in ICRF-193-treated oocytes which contain chromosome bridges, mMBs underwent extensive remodeling, forming a ring-only structure that encircled the chromosome bridge. Under these conditions, AURKC and KIF23/MKLP1 became highly enriched within the bridge-induced ring structure and showed extensive colocalization (Fig. 4D-F; Movie S6). Together, these findings reveal that chromosome bridges induce mMB remodeling that concentrates AURKC at the site of abscission regulation, suggesting that AURKC-KIF23/MKLP1 engagement within the mMB constitutes a key mechanism for abscission delay.

**Figure 4.**
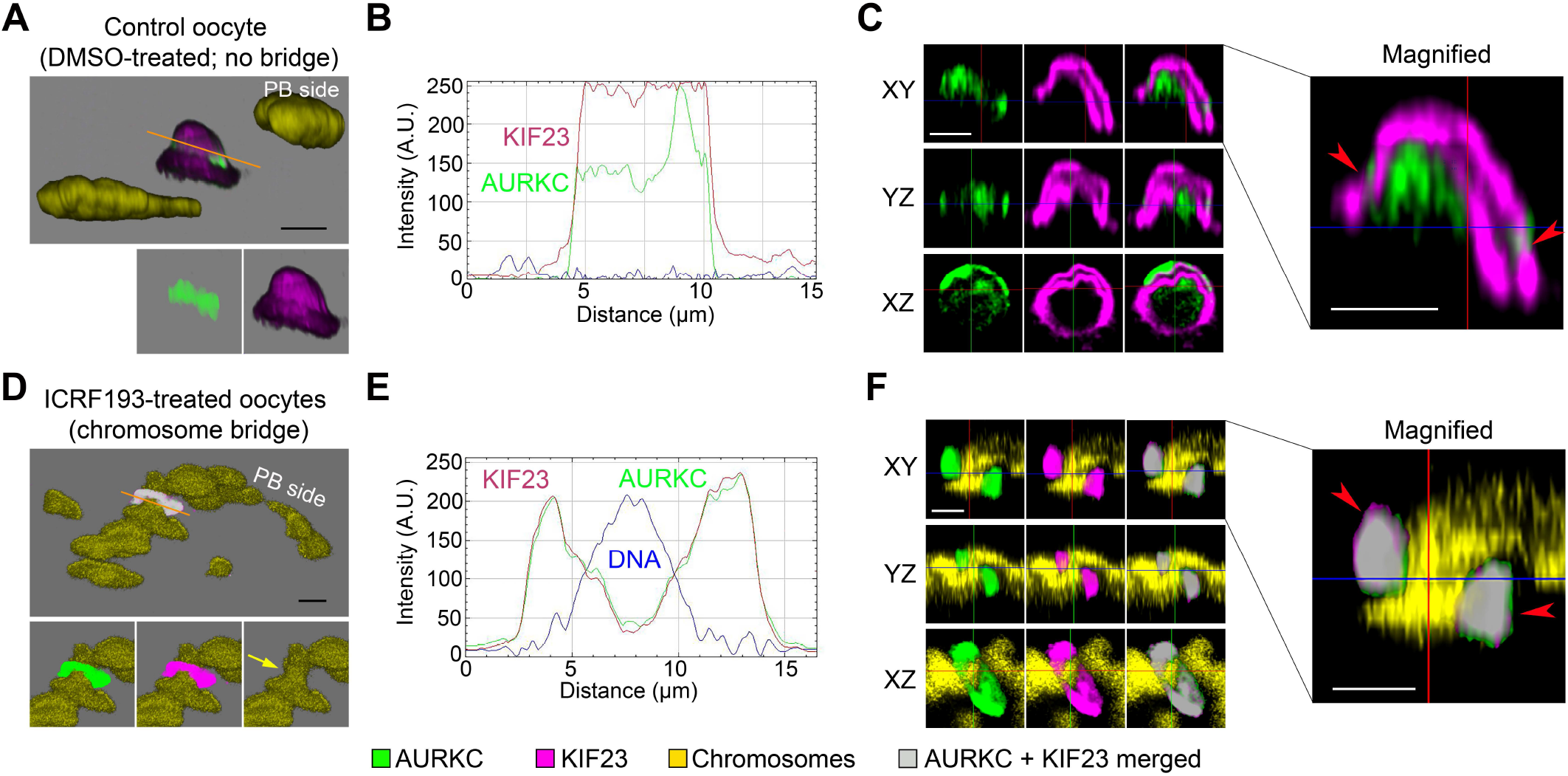
AURKC engages with KIF23/MKLP1 within the meiotic midbody. **(A)** Representative Z-stack projected image showing the mMB in the control (DMSO; n = 38, 3 replicates) oocyte expressing AURKC-mCherry (green) and immunostained for KIF23 (magenta). Chromosomes were stained with DAPI (yellow). The orange line indicates the position of the line scan plot. **(B)** Line-scan fluorescence intensity profile across the meiotic midbody (mMB) shown in (A). **(C)** Orthogonal XY, YZ, and XZ views illustrating the spatial distribution of AURKC and KIF23. Arrowheads indicate AURKC-KIF23 overlap at the ring-cap junction in the control oocyte. **(D)** Representative Z-stack projected image showing the remodeled mMB in the ICRF193-treated oocyte containing a chromosome bridge (n = 45, 3 replicates). **(E)** Line-scan fluorescence intensity profile across the mMB shown in (D). **(F)** Orthogonal XY, YZ, and XZ views illustrating AURKC-KIF23 colocalization within the bridge-induced ring structure of the mMB in the ICRF-193-treated oocyte. A.U., arbitrary units. All scale bars represent 5 µm.

### AURKC phosphorylation of KIF23/MKLP1 safeguards meiosis I abscission fidelity

Because AURKC was enriched with KIF23/MKLP1 throughout the ring-only mMB structures associated with ICRF-193-induced chromosome bridges, we next investigated whether KIF23/MKLP1 phosphorylation is a downstream effector of the AURKC-dependent abscission timing mechanism. In mitotic cells, phosphorylation of KIF23/MKLP1 at serine (S) 904 by AURKB regulates cytokinetic events (16, 22). A published oocyte phosphoproteome dataset identified KIF23/MKLP1-S904 as a phospho-peptide (32). We therefore asked whether AURKC-dependent phosphorylation of KIF23/MKLP1-S904 is required to preserve abscission fidelity during MI. To answer this question, we expressed either wild-type KIF23/MKLP1 (KIF23-WT) or a non-phosphorylatable mutant (KIF23-S904A) in mouse oocytes and induced chromosome bridges using ICRF-193. Cytokinetic outcomes were subsequently monitored by live-cell imaging (Fig. 5A). In KIF23-WT-expressing oocytes, unresolved chromosome bridges were retained within a stable intracellular canal connecting the oocyte and PB, representing the delayed state that allows time for error correction. Notably, a persistent mMB ring surrounded the chromosome bridge, thereby maintaining the intracellular canal (Fig. 5B; Movie S7). In contrast, KIF23-S904A expression markedly compromised this response. The mMB ring was not stably maintained and gradually dissipated from the bridge, thereby failing to sustain an open canal. Consequently, most mutant-expressing oocytes underwent furrow regression accompanied by spindle reunion (Fig. 5B; Movie S7). Quantification of cytokinetic outcomes revealed a striking shift in cytokinetic fates. Whereas 76.7% of KIF23-WT-expressing oocytes maintained an open canal in response to unresolved chromosome bridges, only 4.8% of KIF23-S904A-expressing oocytes retained this state. Conversely, furrow regression occurred in 16.7% of KIF23-WT-expressing oocytes and 85.7% of KIF23-S904A-expressing oocytes (*P* < 0.0001; Fig. 5C). These defects closely phenocopied the cytokinetic abnormalities observed following AURKC inhibition (Fig. 3), demonstrating that KIF23-S904 phosphorylation is required for AURKC-dependent preservation of abscission delay. Collectively, these findings establish that AURKC phosphorylation of KIF23/MKLP1 is a critical regulator of abscission timing, safeguarding cytokinetic fidelity during MI.

**Figure 5.**
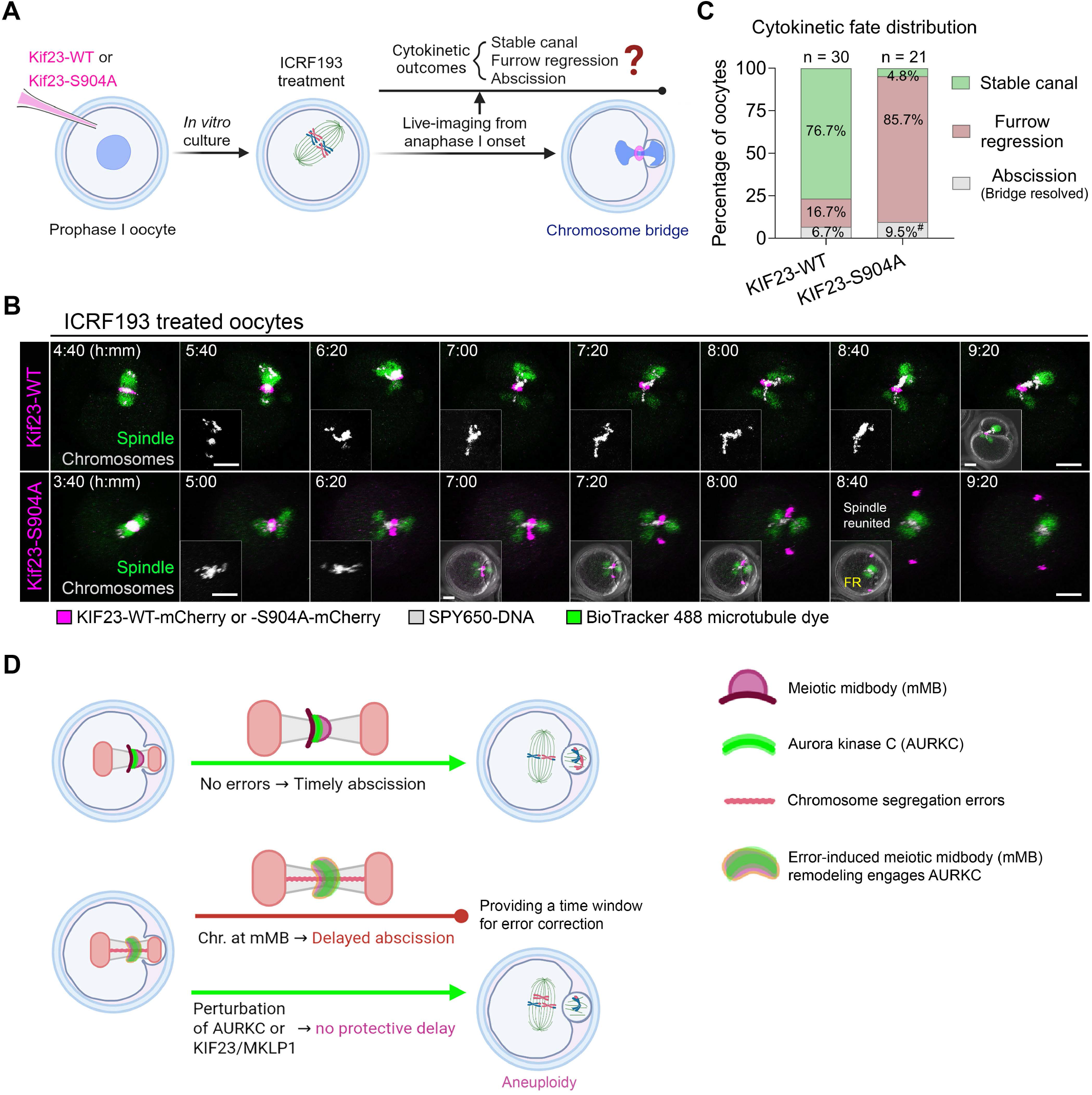
AURKC controls abscission onset through KIF23-Ser904 phosphorylation. **(A)** Schematic of experimental strategy. Created by BioRender. **(B)** Representative time-lapse images of KIF23-WT- and KIF23-S904A-expressing oocytes after ICRF-193-induced chromosome bridge formation. KIF23 is shown in green, spindle microtubules in magenta (BioTracker 488 microtubule dye), and chromosomes in gray (SPY650-DNA). Insets highlight chromosome bridges or show the corresponding brightfield images. FR = furrow regressed. Time is shown in h:min, with the initiation of live imaging at approximately 9.5 h post-release designated as 0:00. Scale bars, 20 µm. **(C)** Quantification of cytokinetic outcomes following chromosome bridge induction in KIF23-WT- and KIF23-S904A-expressing oocytes. Percentages of oocytes exhibiting each outcome are indicated. ^#^ In one of the two oocytes that underwent abscission, all chromosomes were allocated to the oocyte side, resulting in a tetraploid oocyte. Sample sizes (n) are shown above the bars. Data were collected from three independent experiments. Statistical significance was determined using Fisher’s exact test. *P* < 0.0001. **(D)** Proposed model illustrating how AURKC safeguards egg euploidy through temporal regulation of abscission during late meiosis I. In the absence of chromosome segregation errors, oocytes undergo timely abscission. When lagging chromosomes or chromosome bridges persist at the meiotic midbody (mMB), the mMB undergoes remodeling, facilitating AURKC-KIF23 cooperation to sustain an abscission delay. This delay provides a temporal window for chromosome error correction before abscission completion. Disruption of AURKC activity or KIF23 phosphorylation compromises this protective delay, increasing the risk of aneuploidy.

## Discussion

Late meiosis I represents a critical but poorly understood window for safeguarding genome integrity in oocytes. Although chromosome segregation is initiated during anaphase I, faithful chromosome inheritance is not secured until cytokinesis and abscission are complete (4, 13, 17), raising the question of how the timing of these terminal events is coordinated with chromosome segregation. Here, we identify a chromosome segregation-coupled mechanism of abscission timing that safeguards euploidy during mammalian oocyte cytokinesis. We show that AURKC activity is required to maintain proper abscission onset timing during MI, and that premature completion following AURKC inhibition compromises euploidy. Mechanistically, the mMB functions as a dynamic error-response platform in which AURKC and KIF23/MKLP1 engage at the cap-ring junction of the mMB to monitor chromosome segregation status and impose temporal control over abscission. In response to unresolved chromosome segregation errors, such as chromosome bridges, the mMB remodels into a ring-only structure surrounding the bridge, where AURKC-dependent KIF23-S904 phosphorylation sustains a protective delay in abscission. Together, these findings reveal that abscission onset timing is critical for genomic integrity during oocyte meiosis, providing a final opportunity to resolve chromosome segregation errors before irreversible cell separation (Fig. 5D).

Our work highlights that the timing of meiotic abscission constitutes a temporal quality-control mechanism that safeguards chromosome inheritance. Rather than being simply the endpoint of cytokinesis, abscission timing is actively coupled to the status of chromosome segregation, allowing cytokinesis to remain extended when segregation errors require additional time for resolution. This model is consistent with findings in mitotic cells showing that AURKB activity negatively regulates abscission timing. AURKB inactivation accelerates abscission and promotes cytokinetic completion (16, 33). In oocytes, AURKC serves a similar function, as its inhibition shortens the temporal window, leading to premature abscission, furrow regression, and ultimately increased egg aneuploidy. Thus, our findings reveal temporal control of abscission as an underappreciated component of genome protection in mammalian eggs, whereby the duration of cytokinesis is actively tuned to the state of chromosome segregation.

The findings of this study further suggest that the mechanism for abscission onset is organized through spatial and structural remodeling of the mMB. This concept is supported by previous work showing that midbody remodeling during germ cell cytokinesis precedes the formation of ring canals (34), highlighting that the midbody is not a static structure but a dynamically remodeled platform that can adapt to specific cellular demands. The mMB is characterized by a ring-and-cap architecture distinct from that of the somatic midbody (11, 35). Under normal segregation conditions, AURKC and KIF23/MKLP1 engage at the cap-ring junction of the mMB, a spatially restricted domain that may provide a signaling interface for regulating abscission progression. This organization is altered when chromosome segregation remains unresolved. In the presence of chromosome bridges, the mMB loses the cap, leaving only a ring that surrounds the chromosome bridge, accompanied by pronounced enrichment and colocalization of AURKC and KIF23/MKLP1. This remodeling may concentrate AURKC and its downstream machinery at the site where chromosome-cytokinesis coupling is required, thereby sustaining the intracellular canal and delaying abscission until the bridge is resolved (17, 18). In support of this model, preventing KIF23/MKLP1-S904 phosphorylation largely phenocopied AURKC inhibition, causing loss of an intracellular canal and premature furrow regression. When considered alongside the established role of AURKB-dependent KIF23/MKLP1 phosphorylation in mitotic cytokinesis (16, 21, 22), these findings support a model in which AURKC engages KIF23/MKLP1 at the mMB to control abscission onset, thereby providing a protective response to chromosome segregation errors.

Our findings suggest that meiotic abscission delay is a modified version of the mitotic abscission checkpoint (17, 18). In mitosis, the NoCut pathway and related abscission checkpoint mechanisms delay membrane scission in response to persistent chromosome bridges or unresolved chromatin, thereby preventing chromosome damage and tetraploidization (9, 16, 18). Our findings reveal a similar mechanism during oocyte meiosis, in which unresolved chromosome bridges are coupled to delayed abscission. However, a meiotic mechanism operates in this distinct cellular context. Oocyte cytokinesis is highly asymmetric and generates a specialized ring/cap mMB architecture (11), in which AURKC, rather than AURKB, provides the Aurora kinase activity. Thus, meiotic abscission delay is adapted for oocytes but maintains the conserved role ensuring that chromosome segregation is complete before irreversible membrane scission, tailored to the unique architecture and dynamics of oocyte cytokinesis.

This study establishes meiotic abscission as an active mechanism to safeguard chromosome inheritance rather than simply the terminal step of cytokinesis. By coupling abscission timing to the status of chromosome segregation, AURKC provides oocytes with a final window to resolve chromosome segregation errors before cell separation becomes irreversible. This mechanism highlights late meiosis I as an important and previously underappreciated component of genome protection and raises the possibility that failure to control meiotic abscission onset contributes to the vulnerability of oocytes to aneuploidy. The potential relevance of this mechanism to human oocyte quality is supported by accumulating cellular and genetic evidence. Studies of human oocytes have shown that chromosome-mediated spindle assembly is intrinsically error-prone (7). Consequently, homologous chromosome segregation is frequently accompanied by lagging chromosomes and chromosome bridges (7, 8). Given this high burden of segregation errors, appropriate regulation of abscission timing may be particularly important for preserving chromosome inheritance in human oocytes. Consistently, previous genetic studies have implicated AURKC and its associated regulatory machinery in reproductive defects. For example, *AURKC* genetic variants associated with cytokinesis defects in human sperm can perturb meiotic progression when expressed in mouse oocytes (36). Furthermore, a human *KIF20A* genetic variant that disrupts AURKC transport to the mMB is associated with increased egg aneuploidy (27). Together, these findings underscore the potential importance of AURKC-dependent temporal regulation of abscission for oocyte quality and suggest that defective coordination between chromosome segregation and cytokinesis represents a previously underrecognized contributor to meiotic aneuploidy.

## Materials and Methods

### Mouse oocyte collection and culture

The generation, source, and genotyping of *Aurkc*^−/−^ mice were described previously (24). *Aurkc*^−/−^ and CF-1 female mice (Envigo, Indianapolis, IN) were housed on a 12/12-h light–dark cycle with constant temperature and with food and water provided *ad libitum*. Animals were maintained following the Rutgers Institutional Animal Care and Use Committee (IACUC) protocol #201702497 and in accordance with NIH policies. Prophase I-arrested oocytes were collected from ovaries of 6–8 weeks old females injected 48 h earlier with 5 I.U. of pregnant mare’s serum gonadotropin (PMSG, #493-10, Lee BioSolutions, Maryland Heights, MO). Briefly, ovaries were placed in minimal essential medium (MEM) containing 2.5 µM milrinone (#M4659, Sigma-Aldrich, St. Louis, MO) to prevent meiotic resumption and oocytes were isolated by piercing the ovaries with needles. To induce meiotic resumption, oocytes were washed and cultured in milrinone-free Chatot, Ziomek, and Bavister (CZB) medium in a humidified incubator with 5% CO2 in air at 37°C.

### Pharmacological treatments

For all drug treatment experiments, oocytes cultured in CZB media containing the same dilution factor of dimethyl sulfoxide (DMSO, #D2438, Sigma-Aldrich) as the treatment group were used as controls. For acute inhibition of AURKC, oocytes were cultured for 9–9.5 h to reach anaphase I onset and then incubated in CZB medium containing 0.1 µM AZD1152 (#S1147, Selleckchem, Houston, TX). To induce chromosome bridges, oocytes were incubated in CZB medium containing 20 µM ICRF193 (#HY-118590, MedChemExpress, Monmouth Junction, NJ) at approximately 8.7–9 h of culture, shortly before anaphase I onset.

### Western blot

A total of 80 telophase I oocytes were lysed in Laemmli buffer (#161-0737; Bio-Rad, Hercules, CA) and denatured at 95°C for 10 min. Proteins were separated by electrophoresis in 10% SDS-polyacrylamide precast gels (#456-1036; Bio-Rad). The separated polypeptides were transferred to nitrocellulose membrane (#170-4156; Bio-Rad) using a Trans-Blot Turbo Transfer System (Bio-Rad). The membranes were blocked in TBS-T (Tris-buffered saline containing 0.1% Tween-20) supplemented with 5% ECL blocking reagent (#RPN418; Amersham, Buckinghamshire, UK) for 1 h. The membrane was then incubated overnight with a rabbit monoclonal antibody against phospho-Aurora-A (Thr288)/Aurora-B (Thr232)/Aurora-C (Thr198) (1:2000; #2914, Cell Signaling Technology, Danvers, MA). After five washes with TBS-T, the membrane was incubated with an anti-rabbit secondary antibody (1:1,000, #R1006; Kindle Bioscience) for 1 h, followed by five additional washes with TBS-T. Protein signals were detected using ECL Select Western blotting detection reagents (#R1002; Kindle Bioscience) according to the manufacturer’s instructions. The membrane was subsequently stripped using Blot Stripping Buffer (#46430; Thermo Fisher Scientific, Waltham, MA) for 30 min at room temperature and reprobed with a rabbit anti-alpha-Tubulin antibody (1:1,000; #2144; Cell Signaling Technology) for 30 min at room temperature. Secondary antibody incubation and signal detection were performed as described above.

### *In situ* chromosome counting

Chromosome counting was performed as previously described (37). Briefly, metaphase II eggs were incubated with 100 μM monastrol (#M8515, Sigma-Aldrich) in CZB medium for 2 h 15 min and then fixed in 2% paraformaldehyde (PFA; #P6148, Sigma-Aldrich) in phosphate-buffered saline (PBS) for 20 min. Eggs were stained with human anti-centromere antibody (ACA; 1:30; #15-234, Antibodies Incorporated, Davis, CA) to detect centromeres, followed by incubation with Alexa Fluor 633-conjugated goat anti-human IgG (1:200; #A21091, Invitrogen, Carlsbad, CA).

Eggs were then mounted in Vectashield mounting medium (#H-1000, Vector Laboratories, Newark, CA) containing 4,6-diamidino-2-phenylindole dihydrochloride (DAPI; 1:170; #D1306, Life Technologies, Carlsbad, CA). Eggs were imaged using a Leica SP8 laser scanning confocal microscope (Leica Microsystems, Wetzlar, Germany). Chromosome counting was performed with NIH ImageJ (1.54p) software. A euploid mouse egg contains 20 pairs of sister chromatids; any deviation of this number was considered aneuploid.

### Plasmid information and cRNA preparation

The construction of pAURKC-EGFP and pAURKC-mCherry (24), pKIF23-EGFP and pKIF23-mCherry (11) plasmids was described previously. The pGAP43-EGFP plasmid was a gift from Dr. Greg FitzHarris (University of Montreal). Serine 904 in pKIF23-mCherry was mutated to alanine (S904A) using the QuikChange Lightning Multi Site-Directed Mutagenesis Kit (#210515, Agilent Technologies, Santa Clara, CA), generating the non-phosphorylatable pKIF23-S904A-mCherry construct. The primer used to introduce the S904A substitution was 5’-ACTGGTAGTCGGAAACGAAGA**<u>GCG</u>**TCCACCCTA-3’. All constructs were confirmed by whole plasmid sequencing (Azenta, Piscataway, NJ). For *in vitro* transcription, plasmids were linearized and transcribed using a mMESSAGE mMACHINE T7 Transcription Kit (#AM1344, Invitrogen, Carlsbad, CA). All mRNAs were purified using LiCL precipitation and stored at −80°C.

### Microinjection

Prophase-I-arrested oocytes were maintained in MEM medium supplemented with 2.5 µM milrinone to maintain meiotic arrest. Microinjection was performed using a Xenoworks digital microinjector (Sutter Instruments, Novato, CA). *In vitro*-transcribed RNAs were injected at a volume of 8-10 pL per oocyte at the following concentrations: *Aurkc-eGfp*, 100 ng/µL; *Aurkc-mCherry*, 150 ng/µL; *Gap43-eGfp*, 300 ng/µL; *Kif23-eGfp*, 180 ng/µL; *Kif23-mCherry*, 180 ng/µL; *Kif23-S904A-mCherry*, 180 ng/µL. The injected oocytes were incubated in CZB medium supplemented with 2.5 µM milrinone for 3 h or overnight at 37°C in a humidified 5% CO_2_ incubator to allow protein expression before subsequent procedures.

### Live-cell imaging

For live-cell imaging, oocytes were injected with the indicated RNA and incubated with live cell compatible dyes. The oocytes were imaged using a Leica SP8 confocal microscope equipped with a stage-top incubator as described below. The dyes and their concentrations used include CellMask™ Green Actin Tracking Stain (1:2000; #A57243, Invitrogen), BioTracker 488 Green Microtubule Cytoskeleton Dye (1:2000; #SCT142, Sigma-Aldrich), SPY555-DNA (500 nM; #SC201, Spirochrome, Stein am Rhein, Switzerland), SPY650-tubulin (500 nM; #SC503, Spirochrome), and SPY650-DNA (500 nM; #SC501, Spirochrome).

### Immunofluorescence

Between fixation and/or incubation steps, oocytes were washed three times in PBS containing 0.3% bovine serum albumin (BSA), 0.01% Tween-20, and 0.02% sodium azide (blocking solution) for 10 min each. Oocytes were fixed in 2% paraformaldehyde in PBS for 20 min at room temperature. Fixed oocytes were then permeabilized in PBS containing 0.1% Triton X-100 and 0.3% BSA for 20 min. Then the oocytes were incubated with primary antibodies diluted in blocking solution overnight at 4°C. After washing, the oocytes were probed with secondary antibodies in blocking solution in a dark chamber for 1 h at room temperature. Oocytes were mounted in Vectashield supplemented with DAPI. The oocytes were imaged using a Leica SP8 laser scanning confocal microscope as described below.

Primary antibodies included rabbit anti-AURKC (1:500; #A300-BL1217, Bethyl Laboratories, Montgomery, Texas), rabbit anti-KIF23/MKLP1 (1:100; #NBP2-56923, Novus Biologicals, Minneapolis, MN), mouse anti-KIF20A/MKLP2 (1:100; #67190-1-Ig, Proteintech, Rosemont, IL), Alexa Fluor 488-conjugated mouse anti-α-Tubulin (1:100; #322588, Invitrogen), and sheep anti-Tubulin (1:200; #ATN02, Cytoskeleton, Denver, CO). Secondary antibodies from Invitrogen (Carlsbad, CA) were used at a 1:200 dilution, including Alexa Fluor 568-conjugated donkey anti-sheep IgG (#A21099), Alexa Fluor 647-conjugated donkey anti-rabbit IgG (#A31573), Alexa Fluor 568-conjugated donkey anti-rabbit IgG (#A10042), and Alexa Fluor 647-conjugated donkey anti-mouse IgG (#A31571).

### Microscopy and image analysis

Immunofluorescence images of fixed oocytes were acquired using a Leica TCS SP8 laser-scanning confocal microscope equipped with a 63×/1.40 NA oil-immersion Plan-Apochromat objective and four HyD detectors (Leica Microsystems, Wetzlar, Germany). The excitation laser lines were 405, 488, 552, and 638 nm. The emission detection ranges were 419–475 nm for DAPI, 499–539 nm for Alexa Fluor 488, 575–619 nm for Alexa Fluor 568, and 650–719 nm for Alexa Fluor 647. Images were acquired using Leica Application Suite X software (LASX, version 3.5.7.23225). Z-stacks comprising 16–42 optical sections at 0.5-µm intervals were acquired at a resolution of 1024 × 1024 pixels and a scan speed of 400 Hz, using the between-lines acquisition mode and zoom factors ranging from 3.0 to 5.0.

Images used to assess AURKC-KIF23/MKLP1 engagement were acquired using the same SP8 confocal microscope equipped with the Lightening adaptive deconvolution module. Z-stacks comprising 32-48 optical sections at 0.29-0.32-µm intervals (system optimized) were acquired at a resolution of 1024 × 1024 pixels and a scan speed of 200 Hz, using the between-lines acquisition mode and a zoom factor of 4.0.

Live-cell imaging was performed using the same Leica TCS SP8 confocal microscope equipped with a 40×/1.3 NA oil-immersion Plan-Apochromat objective. Live oocytes were incubated in an 18-well glass bottom µ-slide (#81817, Ibidi GmbH, Gräfelfing, Germany) placed in a humidified STX Stage-Top incubator (Tokai Hit, Shizuoka, Japan) maintained at 37°C and 5% CO2. Z-stacks spanning the entire oocyte were acquired at 4.0-µm intervals, with 16-20 optical sections per stack and zoom factors ranging from 1.20 to 1.35. Images were collected every 15-20 min at a resolution of 1024 × 1024 pixels and a scan speed of 400 Hz.

Images were processed and analyzed using NIH ImageJ (version 1.54p) or Imaris (version 9.9.1; Bitplane, Zürich, Switzerland). Fluorescence intensity profiles were analyzed using ImageJ. A straight-line region of interest was drawn across the structure of interest. Fluorescence intensity profiles for each channel were obtained using the Multichannel Plot Profile function.

### Laser ablation of chromosome bridges

Prophase I-arrested oocytes were cultured in CZB medium to allow meiotic maturation. At 5 h, oocytes were transferred to CZB medium supplemented with SPY555-DNA (500 nM; #SC201, Spirochrome) and SPY650-tubulin (500 nM; #SC503, Spirochrome). At 9 h, the oocytes were transferred to CZB medium containing the same fluorescent dyes and 20 µM ICRF193 in an 18-well glass bottom µ-slide (#81817, Ibidi). At 14 h, the μ-slide containing oocytes were placed in a humidified stage-top incubator maintained at 37°C and 5% CO2, which was mounted on a Leica TCS SP8 confocal microscope equipped with a 63×/1.40 NA oil-immersion Plan-Apochromat objective.

Beginning at 16 h, chromosome bridges were severed using a galvo-steered Andor MicroPoint Laser Illumination and Ablation System (Oxford Instruments, Buckinghamshire, UK) coupled to the confocal microscope and equipped with a 435-nm dye cell. Ablations were conducted through Andor iQ3 software in coordination with LASX-managed video acquisition. The MicroPoint laser was operated at a repetition rate of 16 Hz, with 45 3-ns pulses and energy settings ranging from 60 to 70. The laser was directed to the region of interest spanning the chromosome bridge. During ablation, images were acquired in continuous mode at a resolution of 1024 × 1024 pixels and a scan speed of 1,000 Hz. Following bridge ablation, imaging was continued for several minutes to monitor the initial separation of the chromosome masses. An additional image was acquired 1 to 1.5 h after ablation to assess the subsequent abscission status.

### Statistical analysis

Statistical analyses were performed using GraphPad Prism (version 11.1.0; GraphPad Software, Boston, MA). Data are presented as mean ± SD or mean ± SEM, as indicated in the figure legends. For comparisons between two groups, unpaired two-tailed Student’s *t*-tests or Welch’s *t*-tests were used, as appropriate. Welch’s *t*-test was used when equal variances could not be assumed. Categorical data, including the frequencies of cytokinetic fate outcomes following chromosome bridge induction, were analyzed using Fisher’s exact test. The progression of polar body extrusion initiation (PBE-I) over time was analyzed by linear regression, and the slopes of the fitted regression lines were compared between treatment groups. The numbers of oocytes and independent experiments are indicated in the corresponding figure legends. Statistical significance was defined as *P* < 0.05. Exact *P* values or significance thresholds are indicated in figure legends.

## Acknowledgments

We thank members of the Schindler laboratory for their helpful comments and discussion. We acknowledge Dr. Greg FitzHarris (University of Montreal) for sharing the Gap43-eGfp construct. This work was supported by the National Institutes of Health (NIH) grant R35GM136340 to K.S. M.A.B. was supported by the NIH Institutional Research and Academic Career Development Award (IRACDA) program (5K12GM093854).

## Author Contributions

S.T. and K.S. designed research; S.T. and M.A.B. performed research; K.S. contributed new reagents/analytic tools; S.T. analyzed data; and S.T. and K.S. wrote the paper.

## Competing Interest Statement

The authors declare no competing interest.

## Supporting Information

### Figure Legends

**Fig. S1.**
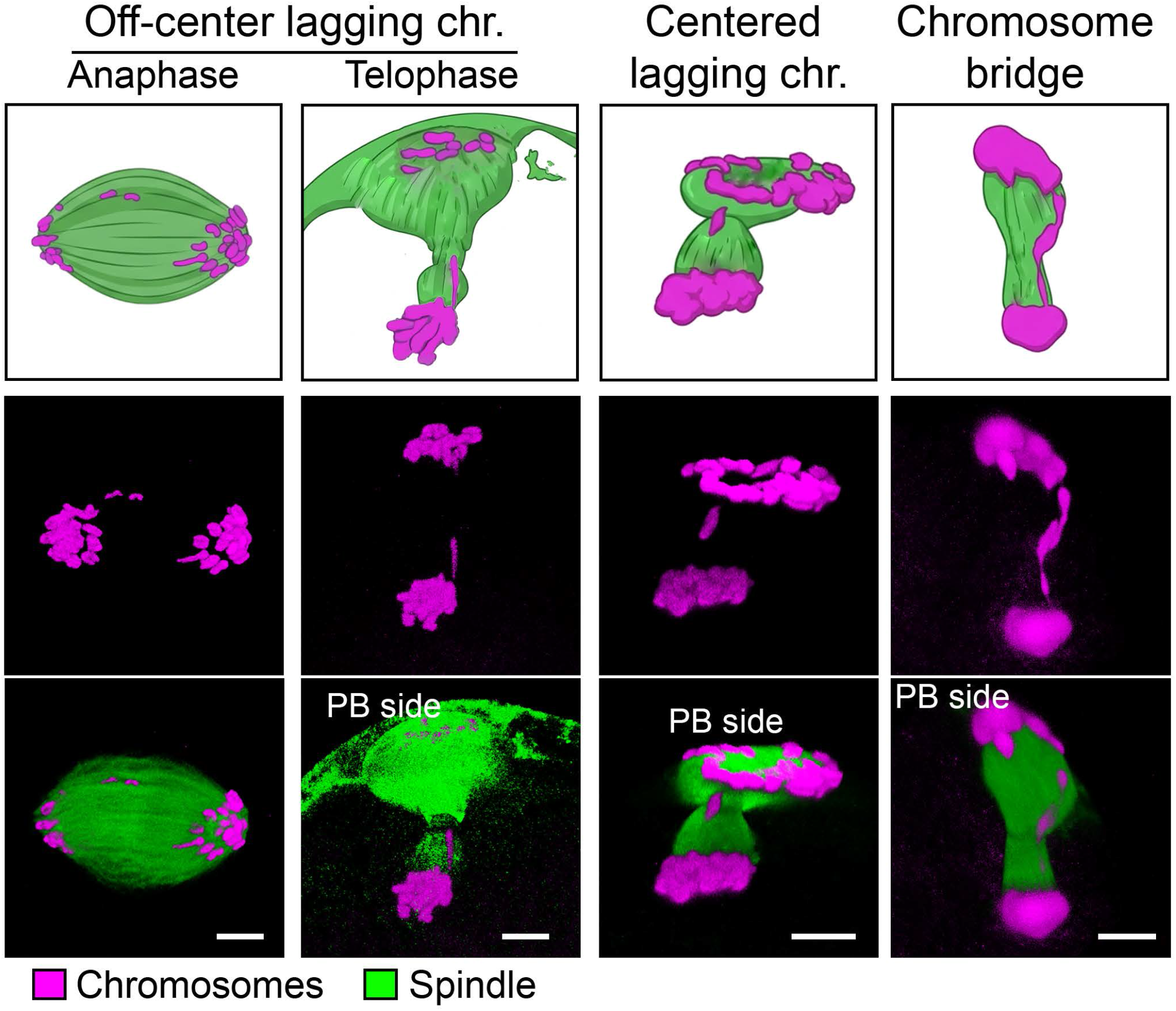
Chromosome bridges and lagging chromosomes occur during cytokinesis in unperturbed meiosis I oocytes. Representative images showing chromosome segregation errors during meiosis I cytokinesis, including off-center lagging chromosomes, centrally located lagging chromosomes, and chromosome bridges. Oocytes were fixed and stained with anti-tubulin antibodies to visualize the spindle (green) and DAPI to visualize chromosomes (magenta). Schematic illustrations of each phenotype are shown above the corresponding images. Chr, Chromosomes; PB, polar body. All scale bars represent 10 µm. These oocyte cytokinesis images were obtained from control groups in routine immunofluorescence experiments and illustrate the occurrence of spontaneous chromosome segregation errors under standard culture conditions. N and biological replicates are not applicable.

**Fig. S2.**
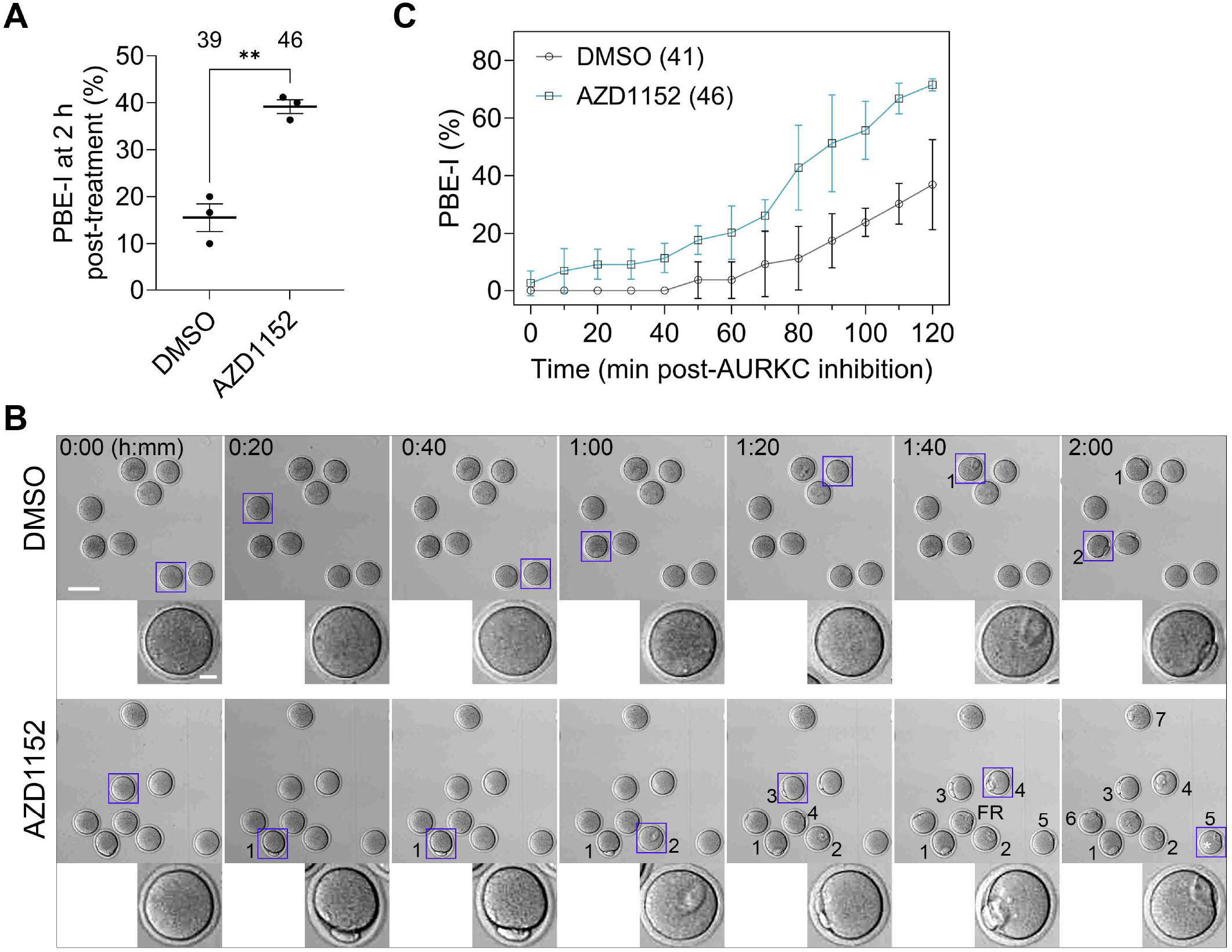
AURKC inhibition accelerated polar body extrusion initiation. **(A)** The percentage of oocytes that initiated polar body extrusion (PBE-I) after 2h of treatment with vehicle control (DMSO) or the AURKC inhibitor AZD1152. Data are presented as mean ± SEM of 3 replicates (n = 39 DMSO; 46 AZD1152). Two-tailed unpaired *t*-test. \*\**P* = 0.002. **(B)** Representative time-lapse images showing PBE-I dynamics during the 2 h of AZD1152 treatment compared to DMSO control. Numbers indicate individual oocytes that initiated PBE-I. FR, furrow regression. Time is shown as h:mm, with 0:00 corresponding to the start of live-cell imaging, which began shortly after inhibitor addition. Blue boxes highlight representative oocytes, with enlarged views shown below. Scale bars, 100 µm (main images) and 20 µm (insets). **(C)** Cumulative percentage of oocytes undergoing PBE-I over time following treatment with DMSO or AZD1152. Numbers in parentheses indicate the total number of oocytes per group. Data are presented as mean ± SD from three independent experiments. Linear regression analysis revealed a significantly steeper rate of PBE-I progression in AZD1152-treated oocytes than in DMSO controls (0.6027 vs 0.3018; *P* < 0.0001).

**Fig. S3.**
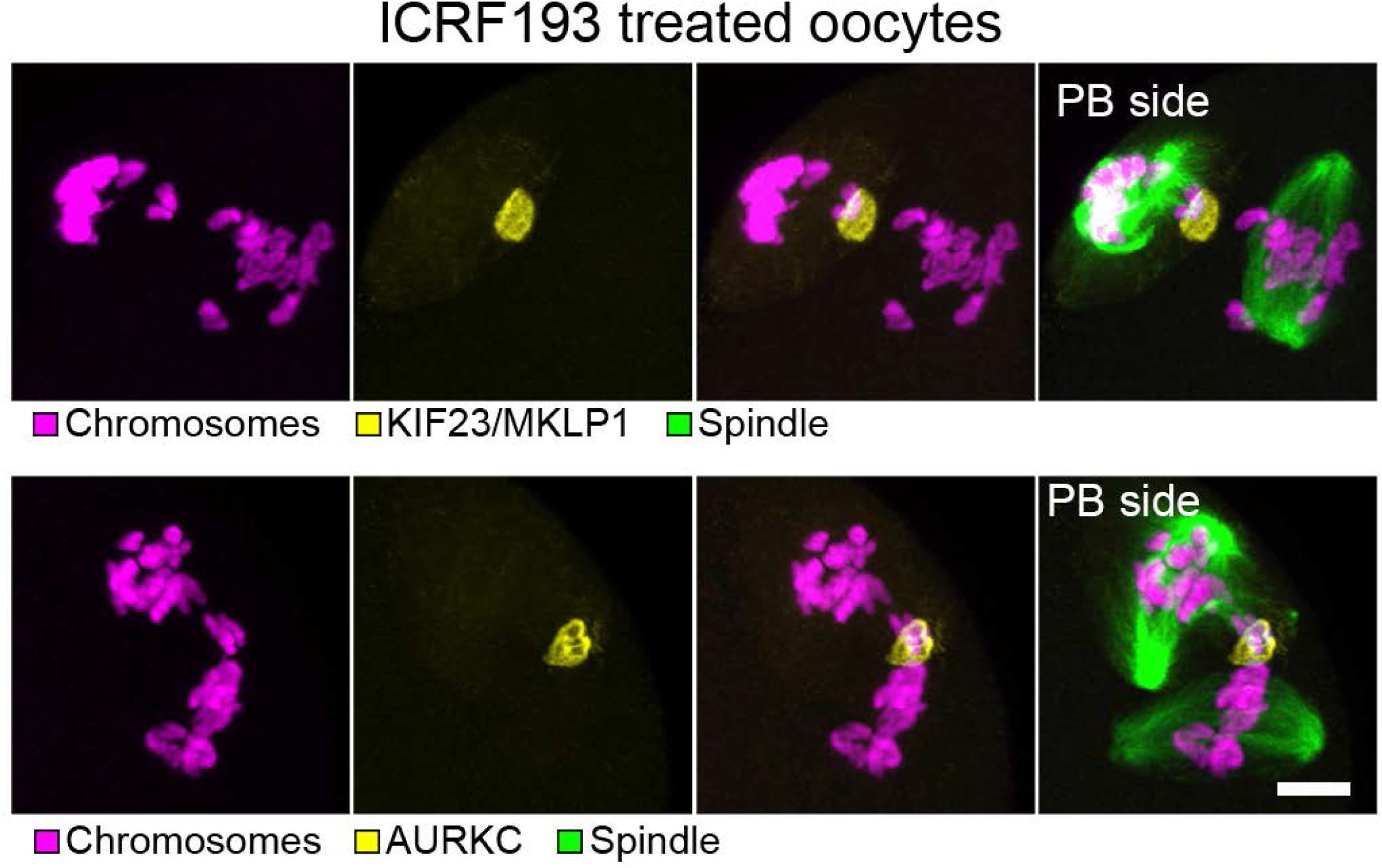
Chromosome bridges induce remodeling of the meiotic midbody and redistribution of AURKC. Representative immunofluorescence images of ICRF-193-treated oocytes exhibiting delayed abscission. Oocytes were fixed and immunostained for KIF23/MKLP1 (n = 56, 3 replicates) or AURKC (n = 51, 3 replicates) (yellow), together with anti-tubulin antibodies (green) and DAPI (magenta) to visualize spindle and chromosomes, respectively. Both KIF23/MKLP1 and AURKC accumulated around the chromosome bridge. PB, polar body. Scale bar, 10 µm.

**Movie S1. The correction of a chromosome-segregation error during abscission delay**

Representative live-cell imaging of a mouse oocyte undergoing meiosis I (MI) cytokinesis. A mis-segregated chromosome was shown to be corrected during the abscission delay, with the chromosome returning toward the main chromosome mass before completion of abscission. Chromosomes (magenta) and spindle microtubules (green) were visualized with SPY555-DNA and SPY650-tubulin, respectively. Time is shown in h:min, with anaphase onset set to 0:00. Scale bar, 20 µm. Stills are shown in **Fig. 1E**.

**Movie S2. AURKC inhibition accelerated polar body extrusion initiation**

Representative live-cell imaging showing polar body extrusion initiation (PBE-I) dynamics during the 2 h of AZD1152 treatment compared to DMSO control. Time is shown as h:mm, with 0:00 corresponding to the start of live-cell imaging, which began shortly after inhibitor addition. Scale bar, 100 µm. Stills are shown in **Fig. S2B**.

**Movie S3. AURKC activity is essential for proper abscission onset timing during meiosis I**

Representative live-cell imaging of DMSO- and AZD1152-treated oocytes expressing GAP43-EGFP (plasm membrane; cyan). Chromosomes (green) and spindle (magenta) were labeled with SPY555-DNA and SPY650-tubulin, respectively. Time is shown in h:min, with anaphase I onset defined as 0:00. Scale bar, 30 µm. Stills are shown in **Fig. 2E**.

**Movie S4. AURKC maintains abscission delay in response to chromosome bridges**

Representative live-cell imaging of ICRF-193-treated control and AURKC-inhibited oocytes stained with CellMask Green Actin (F-actin; green), SPY555-DNA (chromosomes; grey) and SPY650-tubulin (spindle; magenta). Time is shown as h:min, with the initiation of live imaging at approximately 9.5 h post-release defined as 0:00. Scale bar, 20 µm. Stills are shown in **Fig. 3B**.

**Movie S5. Severing of the chromosome bridge restores cytokinetic abscission**

Representative live-cell imaging showing laser-mediated severing of a persistent chromosome bridge in an ICRF-193-treated oocyte undergoing abscission delay. Following bridge severing, the oocyte completed abscission, resulting in physical separation of the oocyte and the first polar body (PB). Chromosomes (magenta) and the spindle (green) were visualized with SPY555-DNA and SPY650-tubulin, respectively. N = 24 oocytes from 3 independent replicates. Scale bar, 20 µm.

**Movie S6. AURKC and KIF23/MKLP1 engagement within the meiotic midbody**

Three-dimensional reconstruction of confocal Z-stack images of DMSO- or ICRF193-treated oocytes expressing AURKC-mCherry (green) and immunostained for KIF23 (magenta). Chromosomes were stained with DAPI (blue). Rotating views illustrate AURKC–KIF23 overlap at the cap–ring junctional region of the mMB in control oocytes and extensive AURKC–KIF23 colocalization within the bridge-induced ring structure of the mMB in ICRF193-treated oocytes. Scale bar, 10 µm.

**Movie S7. KIF23-Ser904 phosphorylation is required for maintaining abscission delay**

Representative live-cell imaging of KIF23-WT- and KIF23-S904A-expressing oocytes following ICRF193-induced chromosome bridge formation. KIF23 is shown in green, spindle microtubules in magenta (BioTracker 488 microtubule dye), and chromosomes in gray (SPY650-DNA). Time is shown in h:min, with the initiation of live imaging at approximately 9.5 h post-release defined as 0:00. Scale bar, 20 µm. Stills are shown in **Fig. 5B**.

## Notes

### Competing Interest Statement

The authors have declared no competing interest.

